# Transcriptomic resources for all life stages and both sexes of the spotted lanternfly, *Lycorma delicatula* White

**DOI:** 10.64898/2026.12.07.771117

**Authors:** Sam D. Heraghty, Dawn E. Gundersen-Rindal, Xingeng Wang, Nicole G. Novak, Michael E. Sparks

## Abstract

The spotted lanternfly, *Lycorma delicatula* White, is an invasive pest that has posed a destructive threat to American agricultural and forest industries since it was first detected in the United States in 2014. This manuscript describes a replicated transcriptomic dataset spanning its full developmental cycle (including eggs, 1^st^-4^th^ instar nymphs, and adults of both sexes). The RNA-Seq data generated were used to produce a genome-guided transcriptome assembly of 501,540 unique transcripts and to identify life stage- and sex-specific gene expression patterns. A total of 9,959 genes was observed to be differentially expressed from an overall set of 401,351 genes. This dataset could be useful in identifying genes to target for RNAi-based biopesticide formulations or for reverse genetics experiments to better understand the mechanisms underlying spotted lanternfly development. It is valuable for future comparative transcriptomics and genome annotation work and can help to guide biochemical experiments characterizing insect pheromone biosynthesis.

## Data Description

### Context

The spotted lanternfly (Figure 1), *Lycorma delicatula* White, is a hemipteran agricultural pest native to Asia that was first identified in the United States, in Pennsylvania, in 2014 [1]. This species has subsequently spread throughout the northeast and mid-Atlantic regions of the U.S. and is poised to continue spreading throughout the country [2]. Additionally, though not yet present in Europe, concern exists that it will invade there, too [3]. Spotted lanternfly is polyphagous, but its preferred host is tree of heaven (ToH), *Ailanthus altissima* (Mill.) Swingle, which plays a vital role in its life cycle and is found both in the insect’s native and invaded ranges [1]. Studies have shown that spotted lanternfly can complete its life cycle on other host plants, including *Salix babylonica* and *Acer saccharinum*, but that fitness was reduced in the absence of ToH [4–6]. The full economic threat this species poses is still being assessed [1], but current evidence suggests the viticulture industry may be particularly vulnerable. Some work has found that spotted lanternfly infestations lower grapevine yield and economic studies suggested multimillion-dollar losses were realized in both New York state [7] and Pennsylvania [8]. Beyond agricultural damage, the spotted lanternfly is a landscaping nuisance, and high-density infestations can be disruptive to both homeowners and commercial venues, especially those associated with grape production (e.g., winery tasting rooms and wedding venues) [1,9].

**Figure 1:**
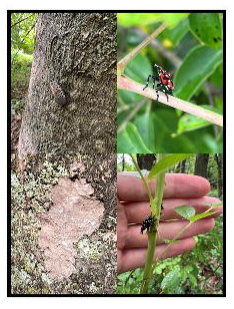
Developmental stages of spotted lanternfly. The top left panel presents an adult, the top right shows a 4^th^ instar individual, the bottom left presents an egg mass, and the bottom right shows a 3^rd^ instar individual.

Given the rapid spread and many known and unknown ecological and economic issues associated with this pest, there is considerable interest in designing effective population control measures. This study provides transcriptomic resources across multiple life stages and both sexes, as needed for development of various molecular control techniques (for instance, identifying candidate gene targets for use with RNAi-based biopesticides). For designing biomolecular pesticides, it is important to understand when and by how much a given gene is expressed [10]. The transcriptomic resources presented here will complement those from other hemipterans, including *Bagrada hilaris* [11] and *Oxycarenus hyalinipennis* [12], and will contribute to understanding developmental pathways in insects more generally. A recently sequenced and annotated genome for this species [13] was utilized for assembling an accurate transcriptome from the RNA-Seq resources presented here. Overall, this transcriptomic dataset should be useful both in developing new and innovative control methods, and in exploring developmental and functional biology within hemipterans more broadly.

### Methods

Eggs, 1^st^ through 4^th^ instar nymphs, and adult males were collected from a laboratory colony reared on ToH and maintained by the USDA-ARS Beneficial Insects Introduction Research Unit in Newark, DE, USA. Owing to limited biomaterial availability, adult female samples were wild caught from 39.03263°N, 76.93741°W at the Beltsville Agricultural Research Center (Beltsville, MD, USA) on September 8, 2025. Additionally collected were 2^nd^ and 3^rd^ instar samples from the Delaware lab colony, but these were instead reared on grapevine (specifically, pinot noir (*Vitis vinifera*) vines grafted to 3309 root stock sourced from Double A Vineyards, Fredonia, NY, USA).

Three biological replicates (bioreps) apiece for each sampled group (see Table 1) were prepared, with each biorep consisting of 3-5 pooled individuals. Total RNA was isolated using the RNAqueous Kit (Thermo Fisher Scientific, Inc). Insects were homogenized in 400µl lysis/binding solution for 60s (4m/s) in a Fast-Prep24 homogenizer (MP Biomedicals) in 2ml tubes containing Lysing Matrix A (MP Biomedicals), and the lysate was processed according to kit protocol. After elution, total RNA was treated with DNase using a TURBO DNA-free Kit (Thermo Fisher Scientific) following the manufacturer’s protocol. RNA quality and quantity was verified and sent to the Georgia Genomics and Bioinformatics Core (University of Georgia, Athens, GA, USA). Libraries were constructed from submitted RNA samples using an Illumina Stranded mRNA prep. Resulting libraries were equimolarly pooled based on DNA concentrations determined through photospectropic measures of SYBR green and based on average fragment size as determined by an Advanced Analytical Fragment Analyzer. The final pool was quantified with Qubit version 4 and using qPCR (KAPA Library Quant Kit), which was performed on a Roche LightCycler 480 II. Analysis of qPCR fluorescent data was performed in LightCycler 480 software version 1.5.1.62 SP3. The distribution of DNA fragment sizes of the final pool was quantified with an Advanced Analytical Fragment Analyzer. To avoid any batch variation, the pooled libraries were sequenced together on a single P3 flow cell on an Illumina NextSeq 2000 using a P3 XLEAP-SBS 200 cycle reagent kit, which produces 100 bp paired-end reads. Read quality was assessed using FastQC [14] (see the supplemental file entitled “fqc_html.tar.gz” [15]).

**Table 1:**
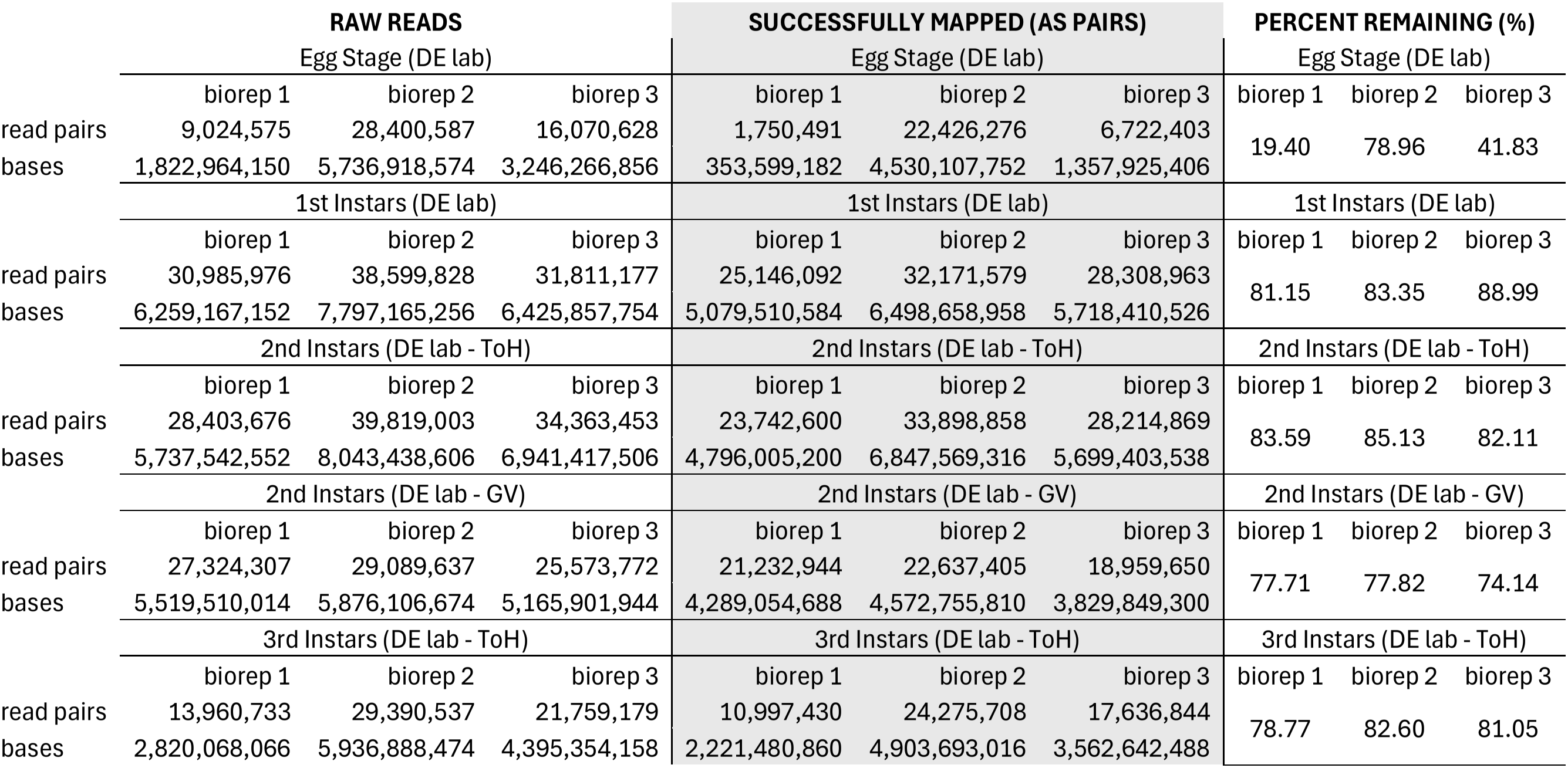
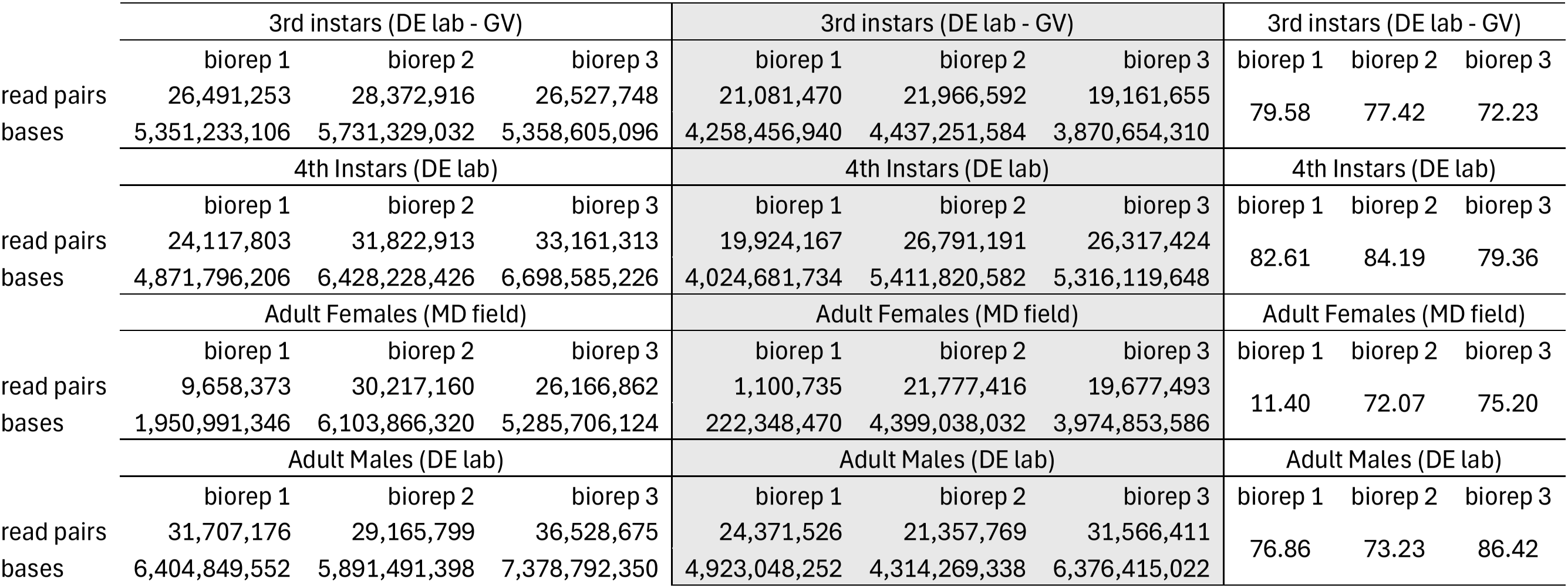
Sequencing volumes for each sample both before and after filtering against the reference genome, as well as the percentage of reads remaining after filtering. Target read length was 100bp. DE ∼ Delaware, MD ∼ Maryland, ToH ∼ tree of heaven (*A. altissima*), GV ∼ grapevine (*V. vinifera*).

|  | **RAW READS** |  |  | **SUCCESSFULLY MAPPED (AS PAIRS)** |  |  | **PERCENT REMAINING (%)** |  |  |
|---|---|---|---|---|---|---|---|---|---|
|  | Egg Stage (DE lab) |  |  | Egg Stage (DE lab) |  |  | Egg Stage (DE lab) |  |  |
|  | biorep 1 | biorep 2 | biorep 3 | biorep 1 | biorep 2 | biorep 3 | biorep 1 | biorep 2 | biorep 3 |
| read pairs | 9,024,575 | 28,400,587 | 16,070,628 | 1,750,491 | 22,426,276 | 6,722,403 | 19.40 | 78.96 | 41.83 |
| bases | 1,822,964,150 | 5,736,918,574 | 3,246,266,856 | 353,599,182 | 4,530,107,752 | 1,357,925,406 |  |  |  |
|  | 1st Instars (DE lab) |  |  | 1st Instars (DE lab) |  |  | 1st Instars (DE lab) |  |  |
|  | biorep 1 | biorep 2 | biorep 3 | biorep 1 | biorep 2 | biorep 3 | biorep 1 | biorep 2 | biorep 3 |
| read pairs | 30,985,976 | 38,599,828 | 31,811,177 | 25,146,092 | 32,171,579 | 28,308,963 | 81.15 | 83.35 | 88.99 |
| bases | 6,259,167,152 | 7,797,165,256 | 6,425,857,754 | 5,079,510,584 | 6,498,658,958 | 5,718,410,526 |  |  |  |
|  | 2nd Instars (DE lab - ToH) |  |  | 2nd Instars (DE lab - ToH) |  |  | 2nd Instars (DE lab - ToH) |  |  |
|  | biorep 1 | biorep 2 | biorep 3 | biorep 1 | biorep 2 | biorep 3 | biorep 1 | biorep 2 | biorep 3 |
| read pairs | 28,403,676 | 39,819,003 | 34,363,453 | 23,742,600 | 33,898,858 | 28,214,869 | 83.59 | 85.13 | 82.11 |
| bases | 5,737,542,552 | 8,043,438,606 | 6,941,417,506 | 4,796,005,200 | 6,847,569,316 | 5,699,403,538 |  |  |  |
|  | 2nd Instars (DE lab - GV) |  |  | 2nd Instars (DE lab - GV) |  |  | 2nd Instars (DE lab - GV) |  |  |
|  | biorep 1 | biorep 2 | biorep 3 | biorep 1 | biorep 2 | biorep 3 | biorep 1 | biorep 2 | biorep 3 |
| read pairs | 27,324,307 | 29,089,637 | 25,573,772 | 21,232,944 | 22,637,405 | 18,959,650 | 77.71 | 77.82 | 74.14 |
| bases | 5,519,510,014 | 5,876,106,674 | 5,165,901,944 | 4,289,054,688 | 4,572,755,810 | 3,829,849,300 |  |  |  |
|  | 3rd Instars (DE lab - ToH) |  |  | 3rd Instars (DE lab - ToH) |  |  | 3rd Instars (DE lab - ToH) |  |  |
|  | biorep 1 | biorep 2 | biorep 3 | biorep 1 | biorep 2 | biorep 3 | biorep 1 | biorep 2 | biorep 3 |
| read pairs | 13,960,733 | 29,390,537 | 21,759,179 | 10,997,430 | 24,275,708 | 17,636,844 | 78.77 | 82.60 | 81.05 |
| bases | 2,820,068,066 | 5,936,888,474 | 4,395,354,158 | 2,221,480,860 | 4,903,693,016 | 3,562,642,488 |  |  |  |
|  | 3rd instars (DE lab - GV) |  |  | 3rd instars (DE lab - GV) |  |  | 3rd instars (DE lab - GV) |  |  |
|  | biorep 1 | biorep 2 | biorep 3 | biorep 1 | biorep 2 | biorep 3 | biorep 1 | biorep 2 | biorep 3 |
| read pairs | 26,491,253 | 28,372,916 | 26,527,748 | 21,081,470 | 21,966,592 | 19,161,655 | 79.58 | 77.42 | 72.23 |
| bases | 5,351,233,106 | 5,731,329,032 | 5,358,605,096 | 4,258,456,940 | 4,437,251,584 | 3,870,654,310 |  |  |  |
|  | 4th Instars (DE lab) |  |  | 4th Instars (DE lab) |  |  | 4th Instars (DE lab) |  |  |
|  | biorep 1 | biorep 2 | biorep 3 | biorep 1 | biorep 2 | biorep 3 | biorep 1 | biorep 2 | biorep 3 |
| read pairs | 24,117,803 | 31,822,913 | 33,161,313 | 19,924,167 | 26,791,191 | 26,317,424 | 82.61 | 84.19 | 79.36 |
| bases | 4,871,796,206 | 6,428,228,426 | 6,698,585,226 | 4,024,681,734 | 5,411,820,582 | 5,316,119,648 |  |  |  |
|  | Adult Females (MD field) |  |  | Adult Females (MD field) |  |  | Adult Females (MD field) |  |  |
|  | biorep 1 | biorep 2 | biorep 3 | biorep 1 | biorep 2 | biorep 3 | biorep 1 | biorep 2 | biorep 3 |
| read pairs | 9,658,373 | 30,217,160 | 26,166,862 | 1,100,735 | 21,777,416 | 19,677,493 | 11.40 | 72.07 | 75.20 |
| bases | 1,950,991,346 | 6,103,866,320 | 5,285,706,124 | 222,348,470 | 4,399,038,032 | 3,974,853,586 |  |  |  |
|  | Adult Males (DE lab) |  |  | Adult Males (DE lab) |  |  | Adult Males (DE lab) |  |  |
|  | biorep 1 | biorep 2 | biorep 3 | biorep 1 | biorep 2 | biorep 3 | biorep 1 | biorep 2 | biorep 3 |
| read pairs | 31,707,176 | 29,165,799 | 36,528,675 | 24,371,526 | 21,357,769 | 31,566,411 | 76.86 | 73.23 | 86.42 |
| bases | 6,404,849,552 | 5,891,491,398 | 7,378,792,350 | 4,923,048,252 | 4,314,269,338 | 6,376,415,022 |  |  |  |

Sequenced samples were first aligned to a chromosome-level reference genome, GCA_047948215.1 haplotype “215” from [13], using the STAR alignment software [16,17]. To thoroughly remove potential contaminants, these were then filtered with samtools [18,19] to only retain paired reads such that both sequences successfully mapped to the reference. Filtered reads were then normalized using the *in silico read normalization* utility in Trinity [20,21], and these normalized reads were remapped to the reference assembly, using STAR, the results of which were used as input to Trinity’s genome-guided transcriptome assembly method. Identical sequences among the assembled transcripts were removed to generate a non-redundant transcript set, which was then compared with the NCBI NR protein database [22] using the BLASTx-like mode of DIAMOND [23,24] with default parameter settings. Overall transcriptome completeness was assessed using BUSCO v5.7.1 [25] in transcriptome mode with the hemiptera_odb10 dataset [26].

For all non-redundant transcripts, a longest open reading frame (LORF) was identified in each after six-frame translation using the transeq program from EMBOSS [27,28]. LORFs were then compared with the Pfam database [29,30] using HMMer [31,32] with default parameters. Associated GO terms for protein family matches were identified using the pfam2go table [33,34] (see the supplemental data file entitled “Supp_Tables_SLF.xlsx” for annotation results [15]).

Transcript abundance for all bioreps was estimated using the assembled, non-redundant transcriptome as a reference; filtered, non-normalized RNA-Seq data; and the salmon program [35,36]. Abundance estimates were read into the DESeq2 [37,38] software package using *tximport*, and differential expression for pairwise comparisons was calculated using the *DESeq* function. Differential expression involving 2^nd^ and 3^rd^ instar life stages under the two differing dietary treatments is not reported here because inclusion of these treatment groups would have increased the number of pairwise comparisons from 10 (i.e., 5 *choose* 2) to 36 (9 *choose* 2).

Furthermore, the authors are currently evaluating these data as part of an independent study utilizing this dataset. A gene was considered differentially expressed if the statistical test returned an adjusted p-value < 0.05 and a two-fold or greater change in abundance was observed (see the “E14MF_DEGs_&_gene-level_TPM” sheet in the supplemental data file entitled “Supp_Tables_SLF.xlsx” for more information). Additionally, a variance-stabilized (i.e., homoscedastic) transcript count matrix was generated from the transcript abundance estimates using the *vst* function from DESeq2. Principal Component Analysis (PCA) was performed using the *pca* function from PCAtools [39]. Sample-specific expression values were also estimated, at both the gene and isoform levels, using the RSEM program [40,41] together with the bowtie2 aligner [42,43], as orchestrated using Trinity’s *align and estimate abundance* utility.

Scripts implementing the general pipeline described above have been previously reported by the authors as part of the supplementary information for the transcriptome of *Oxycarenus hyalinipennis*, the cotton seed bug [12], and are available in the archive named “supporting_scripts_CSB.tar.gz” [44]. Those software resources document current best practices in transcriptomics, thereby helping to ensure reproducibility; with minor adjustments, they can be utilized by other researchers studying similar biological systems (as was done here).

Query sequences used to identify likely enzymatic components of a terpene biosynthetic pathway in select shield bugs [11] were similarly used to find closest homologs in *L. delicatula* using either tBLASTx for nucleotide or tBLASTn for protein queries with an E-value threshold of 1E-15. Resultant *L. delicatula* homolog sequences were then used by BLASTx to probe the annotated gene sets from three related planthoppers: small brown planthopper (*Laodelphax striatellus*; GenBank accession ASM333518v2 [45]), brown planthopper (*Nilaparvata lugens*; GCF_014356525.2 [46]) and white-backed planthopper (*Sogatella furcifera*; see supplementary info from [47]). An E-value threshold of 1E-15 was similarly used and, for cases where multiple matches exhibited an equally low E-value, a closest homolog was arbitrarily selected.

### Data validation and quality control

The quality of all sequencing data used was verified as being of sufficiently high quality by the internal quality control checks implemented in the FastQC program mentioned above.

Additionally, sequencing volumes for each sample, before and after filtering, were calculated to verify that sufficient read depth was achieved (Table 1). Total sequencing volumes were comparable to similar datasets featuring hemipteran insects that have been recently published [12,48]. The assembled transcriptome consists of 501,540 unique mRNA pseudomolecules (encoded by 401,351 genes) with 163,502 (32.6%) of these transcripts having a match with a protein in the NCBI NR database and 56,824 (11.3%) being annotated with a Pfam domain. The BUSCO score for the transcriptome was 93.4% complete with 30.3% being single copy and 63.1% duplicated. Of the remaining BUSCO sequences, 3.2% were fragmented and 3.4% were missing entirely. These metrics again compare favorably with recent findings in other hemipteran transcriptomes [12,48]. As the sequenced biomaterials are from diploid organisms that had not been inbred in culture, the duplication of various BUSCOs is unsurprising. Other possible explanations include ordinary sequencing and assembly errors that are typical of modern transcriptomics projects. A total of 9,960 genes was found to be differentially expressed in at least one comparison and the largest number of differentially expressed genes in a single comparison was 7,176, which was observed between the egg and adult male life stages (Table 2).

**Table 2:** Summary of differentially expressed genes found in each pairwise comparison among life stages and sexes.

|  | Egg | 1<sup>st</sup> Instar | 4<sup>th</sup> Instar | Female | Male |
|---|---|---|---|---|---|
| Egg | - |  |  |  |  |
| 1<sup>st</sup> Instar | 3,158 | - |  |  |  |
| 4<sup>th</sup> Instar | 5,862 | 930 | - |  |  |
| Female | 4,265 | 57 | 1,114 | - |  |
| Male | 7,176 | 947 | 18 | 1,209 | - |

PCA analysis of the data shows that samples largely correspond to *a priori* expectations, with the various life stages clustering together (Figure 2). The PC1 axis generally separates egg samples from non-egg, with egg samples having positive values and all others having negative values. A single adult female biorep is also found on the positive side of PC1, indicating greater within-group variation among the field-collected female samples. The PC2 axis separates all other life stages based on relative age, with earlier developmental stages being more positive-valued. One egg biorep occupied an intermediate position relative to the other egg samples along the PC2 axis. This pattern may reflect biological heterogeneity among egg samples, although the basis for this variation is unknown.

**Figure 2:**
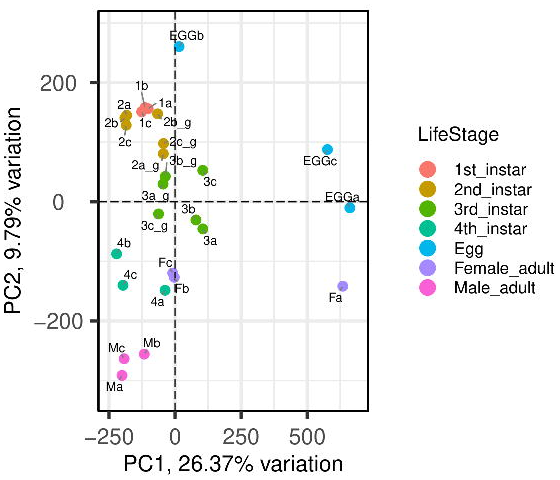
Principal Component Analysis (PCA) of gene expression. Life stages are distinguished by color. All sample-specific points are additionally labeled to indicate their respective life stage (or sex), as well as the bioreplicate identifier: for example, sample “4b” corresponds to replicate ‘b’ of the 4^th^ instar life stage. For 2^nd^ and 3^rd^ instar labels, a “_g” suffix indicates that the sample was reared on grapevine rather than ToH.

The content of the transcriptome itself was also assessed by evaluating differentially expressed genes for a subset of comparisons between various developmental stages and/or sexes to confirm expected patterns. For instance, genes with known male-biased expression were checked for preferential expression in male samples relative to others (such as TRINITY_GG_3882_c2_g1, whose best NCBI NR hit was to XP_068244017.1 male abnormal protein mab-31-like [*Palaemon carinicauda*] and TRINITY_GG_6486_c149_g1_i1, whose best NCBI NR hit was to XP_075214909.1 testis-specific serine/threonine-protein kinase 3-like [*Lycorma delicatula*]). The completeness of the transcriptome was also assessed by identifying homologs of genes known to be involved in the terpene biosynthesis pathway in other hemipteran insects [11] (Table 3). These molecules are involved in various processes, including pheromone biosynthesis, and could be leveraged to create traps for population control. Identifying life stage- and/or sex-specific expression patterns of the enzymatic components of this pathway will be important for an improved understanding of its role in insect chemical ecology. Given the important and practical potential utility for the data, there was interest in identifying these biosynthetic genes in the spotted lanternfly transcriptome as a starting point for future functional studies.

**Table 3.** Transcripts exhibiting homology with terpene biosynthesis-related enzymes in select planthopper species. The reference query sequence(s) for a particular enzyme is indicated, as are the most similar transcripts to these exemplars as observed in *L. delicatula*.

| Enzyme Function | Query Sequences (multiple taxa) | Closest Match in *Lycorma delicatula* | Potential homologs to *L. delicatula* Sequence |  |  |
|  |  |  | *Laodelphax striatellus* | *Nilaparvata lugens* | *Sogatella furcifera* |
|---|---|---|---|---|---|
| acetoacetyl-CoA thiolase | XM_014419845, XM_014386017, XM_015512081 | SLF_4301_c228_g2_i7 | QKKF02019433.1_cds_RZF39932.1_9244 | NC_052510.1_cds_XP_022202941.2_19046 | sfur16042-RB |
| HMG-CoA synthase | XM_014416338 | SLF_5871_c9_g1_i13 | QKKF02013559.1_cds_RZF42992.1_6356 | NC_052516.1_cds_XP_039295601.1_26272 | sfur23064-RC |
| HMG-CoA reductase | X70034, XM_014424783, XM_014391838 | SLF_6362_c39_g2_i2 | QKKF02020956.1_cds_RZF38994.1_10376 | NC_052505.1_cds_XP_039275950.1_4733 | sfur07789-RD |
| mevalonate kinase | XM_014416757, XM_014391202, GEDC01029638 | SLF_1332_c4_g1_i1 | QKKF02031305.1_cds_RZF34507.1_14847 | NC_052513.1_cds_XP_022193085.2_22641 | sfur19585-RA |
| phosphomevalonate kinase | XM_014416475, XM_014398812, GECZ01001991, GEBQ01010256 | SLF_3077_c373_g1_i4 | QKKF02034882.1_cds_RZF33083.1_16239 | NC_052506.1_cds_XP_022203885.2_7878 | sfur06451-RA |
| diphosphomevalonate decarboxylase | XM_018479978, XM_014434730, XM_014399537, GEBQ01002905 | SLF_6924_c6_g1_i58 | QKKF02007863.1_cds_RZF45836.1_3506 | NC_052505.1_cds_XP_039275980.1_4928 | sfur06537-RA |
| IDP isomerase | XM_014415973, GECU01023093, AK417896 | SLF_3775_c40_g1_i2 | QKKF02004048.1_cds_RZF47560.1_1809 | NC_052507.1_cds_XP_039281534.1_10676 | sfur11215-RA |
| FDP synthase-like | XP_014289225 | SLF_6473_c4_g2_i7 | QKKF02010319.1_cds_RZF44795.1_4661 | NC_052505.1_cds_XP_039275971.1_6137 | sfur06814-RD |
| farnesyl diphosphatase | NP_572760 | SLF_50_c0_g1_i5 | QKKF02030383.1_cds_RZF34748.1_14557 | NC_052506.1_cds_XP_022201262.1_7544 | sfur06110-RB |
| farnesol dehydrogenase | XP_014292348 | SLF_2282_c25_g2_i6 | QKKF02025464.1_cds_RZF36996.1_12462 | NC_052504.1_cds_XP_022197341.1_2348 | sfur00936-RA |
| farnesal dehydrogenase | KC243495 | SLF_6027_c1_g1_i2 | QKKF02016774.1_cds_RZF41529.1_7958 | NC_052505.1_cds_XP_039277314.1_5551 | sfur08139-RA |
| juvenile hormone acid methyltransferase | XP_014293044 | SLF_1199_c242_g3_i1 | QKKF02019844.1_cds_RZF39563.1_9914 | NC_052508.1_cds_XP_039284252.1_14097 | sfur11757-RA |
| methyl farnesoate epoxidase | XP_014283057 | SLF_6910_c60_g1_i3 | QKKF02002849.1_cds_RZF48061.1_1282 | NC_052509.1_cds_XP_039286577.1_16331 | sfur17321-RB |

There are several important caveats to this dataset including the adult females being field-sourced, whereas all other samples were reared in a lab culture. Differential expression analyses results comparing females against any other group should be interpreted cautiously because these samples were field-collected not lab-reared. Consequently, observed differences may reflect developmental or sex-specific expression patterns, but may also be influenced by genetic background, physiological state, diet, or environmental exposure. Despite these limitations, many genes previously associated with female-biased expression exhibited elevated expression in all female samples, such as TRINITY_GG_1837_c4_g1_i1, which had a best BLAST hit to XP_075210815.1 cathepsin L-like peptidase isoform X1 [*Lycorma delicatula*] [49,50]. Three samples had relatively low mapping rates (Table 1), which may influence the results of differential expression analysis. For instance, the largest number of differentially expressed genes involved comparison against the egg life stage (Table 2), which had two samples with lower mapping rates (Table 1). Inaccuracies in the reference genome constitute a possible, if only partial, explanation. Because eggs were not surface sterilized prior to RNA extraction, lower mapping rates may also reflect the presence of non-host nucleic acids associated with the sample surface. Another potential explanation is that RNA extraction from eggs may have been inefficient due to limitations of the experimental reagents used on this particular tissue type.

These considerations underscore the general importance of verifying observations with functional genomics experiments to validate the role of a given gene in vivo, which is a universally accepted best practice with respect to utilizing transcriptomics data.

### Re-use potential

There are several avenues by which this dataset could be reused to further the development of population control mechanisms for this pest, as well as to expand the understanding of insect development and evolution in general. To the former point, when selecting genes to target with molecular-based biocontrol methods (e.g., RNAi), it is important to know when and to what degree a gene is expressed [10]. For instance, if a gene is only expressed in early developmental stages, but the application of an RNAi-based biopesticide only targets adults, then the desired effect will not be achieved. Similarly, if the targeted gene is expressed at very high levels, it will take a correspondingly higher dosage of the biopesticide to achieve a functional knockdown of the targeted gene. The dataset is well designed to address these two key questions and thus will be a valuable resource to mine for identifying potential gene targets.

This dataset can also be analyzed to identify genes involved in processes of interest from a control-based perspective, such as sex determination. An understanding of sex determination could be used in conjunction with gene drive technology to achieve population control [51]. Finally, this dataset could be used to explore the differences in gene expression from different diet types, particularly between optimal (including the preferred host, ToH) and suboptimal (such as grapevine, which impairs development) diets [1,52]; indeed, this is being actively investigated by the authors as part of an independent study.

More broadly, this dataset can be used to expand an understanding of evolution and development in hemipteran insects. Currently, there are few studies concerning the mechanisms underlying developmental genetics in the Hemiptera, so further analysis of this dataset may be useful in addressing this research gap. It can be integrated with similar datasets across such other related hemipterans as the cotton seed bug [12], southern green stinkbug [48], and bagrada bug [11] to gain insight into common (or unique) genetic mechanisms underlying development across this insect order.

Similarly, the terpene synthesis-related genes identified in Table 2 can also be used to direct biochemical studies of this species. In particular, the genes identified could be used to guide experiments identifying which tissue types are expressing this class of genes and how their expression may vary in different contexts. Additionally, the data may help efforts to identify and isolate the physiologically important molecules these genes encode, ultimately resulting in the development of new chemical lures for controlling spotted lanternfly. These genes and their products might also be compared against other insects to better understand this biosynthetic pathway in a broader phylogenetic context.

The dataset could be used to support the expansion or improvement of biological sequence resources for this species. For instance, the most recent version of the annotated genome for spotted lanternfly only used RNA-Seq evidence from adults in its annotation pipeline [13]. It is therefore possible that these annotations may be missing some genes that are only expressed at earlier developmental stadia and that using the RNA-Seq data from the dataset reported here could assist in closing such gaps. This dataset could also be used to search for microorganisms that may be associated with this species: in particular, tools such as metaviralSPAdes [53,54] could be used to identify viruses present in the samples, as his been done in other insects [55,56]. Exploring the virome can expand the understanding of this species’ natural history, as well as to identify potential avenues for virus-based population control [57].

### Data availability

The datasets supporting the results of this article are available in the NCBI BioProject repository under accession PRJNA1429378 [58] and in the Open Science Framework [15]. No customized software was used in the production of this dataset and all software used is noted in the Methods section. Default software settings were used throughout, unless otherwise specified.

## Supporting information

SLF SuppData Repository DOI address

## List of abbreviations

U.S.: United States
ToH: Tree of Heaven
USDA-ARS: United States Department of Agriculture – Agricultural Research Service
RNA: Ribonucleic acid
RNAi: Ribonucleic acid interference
RNA-Seq: Ribonucleic acid sequencing
LORF: Longest open reading frame
GO: Gene Ontology
PCA: Principal Component Analysis

## Declarations

### Ethics approval and consent to participate

Not applicable

### Consent for publication

Not applicable

### Authors contributions

S.D.H., D.E.G.-R., X.W., N.N., and M.E.S. were involved in conceptualization, data curation, formal analysis, investigation, methodology, visualization, writing – original draft, and writing review & editing. X.W. and N.N. procured materials for the project, and D.E.G.-R. provided supervision.

## Acknowledgements

Mention of trade names or commercial products in this publication is solely for the purpose of providing specific information and does not imply recommendation or endorsement by the U.S. Department of Agriculture (USDA). The USDA is an equal opportunity provider and employer. This research was supported in part by an appointment to the Agricultural Research Service (ARS) Research Participation Program administered by the Oak Ridge Institute for Science and Education (ORISE) through an interagency agreement between the U.S. Department of Energy (DOE) and the USDA. ORISE is managed by ORAU under DOE contract number DE-SC0014664. All opinions expressed in this paper are the authors’ and do not necessarily reflect the policies and views of USDA, DOE, or ORAU/ORISE.

