## Supplementary material for "Transcriptomic resources for all life stages and both sexes of the spotted lanternfly, *Lycorma delicatula* White": SLF SuppData Repository DOI address

The supplement for this manuscript is wholly available online at the following permanent URL: <https://doi.org/10.17605/OSF.IO/VNQY4> .

(As of 7 December 2026, this URL translates to <https://osf.io/vnqy4/files/osfstorage> .)
